# A chaperone-mediated autophagy-like pathway targets cell-surface proteins to lysosomes

**DOI:** 10.64898/2026.11.30.768338

**Authors:** Djeneba Sidibe, America Bustos Segura, Binita Vedak, Manisha Singh, Annie Walls, Zuhdi Abyjayaab, Raghda E. Eldesouki, Maged M. Harraz

**Affiliations:** Department of Psychiatry, University of Maryland School of Medicine, Baltimore, Maryland 21201; Department of Cell Biology, Johns Hopkins University School of Medicine, Baltimore, Maryland 21205; Genetics Unit, Histology Department, Faculty of Medicine, Suez Canal University, 41522, Ismailia, Egypt; Department of Neurobiology, University of Maryland School of Medicine, Baltimore, Maryland 21201; Department of Pharmacology and Physiology, University of Maryland School of Medicine, Baltimore, Maryland 21201

## Abstract

Cell-surface proteins (CSPs) enable communication with the extracellular environment and are key sources of diagnostic markers and therapeutic targets. The endo-lysosomal system regulates their turnover and recycling, but how individual CSPs are selected for lysosomal delivery remains under investigation. In chaperone-mediated autophagy (CMA), heat shock cognate protein 71 (Hsc70) recognizes KFERQ-like motifs in cytosolic proteins and delivers them to lysosomes through lysosome-associated membrane protein 2A (LAMP2A). We searched the cytoplasmic-facing regions of 2,886 human CSPs and identified KFERQ-like motifs in 1,697 (59%). Interestingly, most of these CSP cytoplasmic motifs are predicted to become active only after post-translational modification, namely, phosphorylation and/or acetylation. CSPs with cytoplasmic motifs are enriched for transporters, ion channels, and G protein-coupled receptors. We show that CMA activation rapidly increases Hsc70 binding to CSPs and promotes their translocation to lysosomes; the CMA inhibitor polyphyllin D (PPD) blocks this effect. Heat stress, another CMA activator, also drives CSPs translocation to lysosomes in a KFERQ- and LAMP2-dependent manner. Together, these findings suggest a previously uncharacterized CMA-like pathway that selectively targets CSPs to lysosomes.

## Introduction

Cell surface proteins (CSPs) mediate intercellular communication, cell interaction with the environment, signal transduction across the plasma membrane, and 66% of approved drugs target CSPs^1^. Unraveling how CSP levels are regulated is essential for understanding the complexities of cellular signal transduction. The endo-lysosomal degradation pathway is the most characterized mechanism for CSPs lysosomal delivery/recycling. Selective CSP targeting depends on motifs in the protein sequence or posttranslational modifications of certain residues. Examples include motifs like YXXΦ, (D/E)XXXL(L/I), and LL motifs, recognized by adaptor protein 2 (AP2) to mediate clathrin-dependent endocytosis also known as receptor-mediated endocytosis. CSPs lacking selective endocytic cytoplasmic motifs are thought to be internalized by clathrin-independent endocytic pathways^2^. Chaperone-mediated autophagy (CMA) is well characterized to selectively target cytoplasmic proteins through heat shock cognate protein 71 (Hsc70)-mediated recognition and binding to KFERQ-like motifs and escort proteins harboring these motifs to the lysosome in a lysosome-associated membrane protein A (LAMP2A)-dependent manner^3–5^. Here, we utilized bioinformatic analysis using the in-silico human surfaceome public resource^1^ providing evidence that the majority of CSPs harbor KFERQ-like motifs in their cytoplasmic domains and show an experimental proof of principle that CMA activation induces the translocation of CSPs to lysosomes in a KFERQ- and LAMP2-dependent manner, suggesting a novel role for a CMA-like pathway in CSPs regulation.

## Results and Discussion

To determine whether CSPs harbor KFERQ-like motifs, we scanned the cytoplasmic-facing regions of 2,886 human CSPs comprising the in-silico human surfaceome^1^ for KFERQ-like motifs using canonical, phosphorylation-, acetylation- and asparagine-based rules^3^ **(Fig. 1a)**. Utilizing the KFERQ-finder web-based resource^3^, we identified a total of 4,805 motifs that map to the cytoplasmic domains of 1,697 CSPs (59% of the surfaceome) **(Fig. 1b)**. Interestingly, only 15% of CSPs harbor canonical KFERQ motifs **(Fig. 1b)** in contrast to 46% in the whole proteome^3^. Two-thirds of the identified CSPs harbor KFERQ-like motifs generated by phosphorylation and/or acetylation **(Fig. 1b, c),** suggesting that the majority of CSPs cytoplasmic KFERQ-like motifs are inducible by post-translational modifications. Comparing the number of CSPs transmembrane passes and the frequency of harboring different KFERQ-like motif classes, we observed that 5-pass transmembrane proteins harbor inducible but not canonical motifs. On the other hand, 80% of ≥18-pass transmembrane proteins harbor canonical motifs **(Fig. 1c)**. Most of the CSPs cytoplasmic KFERQ-like motifs are located near the inner leaflet of the plasma membrane **(Fig. 1d)**. The majority of CSPs harboring KFERQ-like motifs in their cytoplasmic domains contain 1-3 motifs/protein **(Fig. 1e)**. To test whether the occurrence of more than one motif is more common in multi-pass CSPs, we analyzed the correlation between the number of transmembrane passes and number of KFERQ-like motifs **(Fig. 1f)**. There is no correlation between the number of transmembrane passes and the number of motifs per CSP cytoplasmic domain (*R2* = 0.077). Considering the cytoplasmic domain length instead transmembrane passes, the low correlation coefficient (*R2* = 0.36) suggests that the CSP cytoplasmic domain length is not a good predictor for the number of motifs/protein **(Fig. 1g)**. We tested each KFERQ-like motif class for Gene Ontology biological-process enrichment against the whole surfaceome. This analysis revealed relative enrichment of olfactory receptors (especially the asparagine motifs), transporters, G protein-coupled receptors (GPCRs), ion channels, and depletion for cell recognition & regulation of immune effector processes **(Fig. 1h, suppl. table 1).** CSPs that contain no KFERQ-like motifs in their cytoplasmic domains (41% of the surfaceome) show the opposite relative enrichment/depletion pattern **(Fig. 1h).**

**Figure 1.**
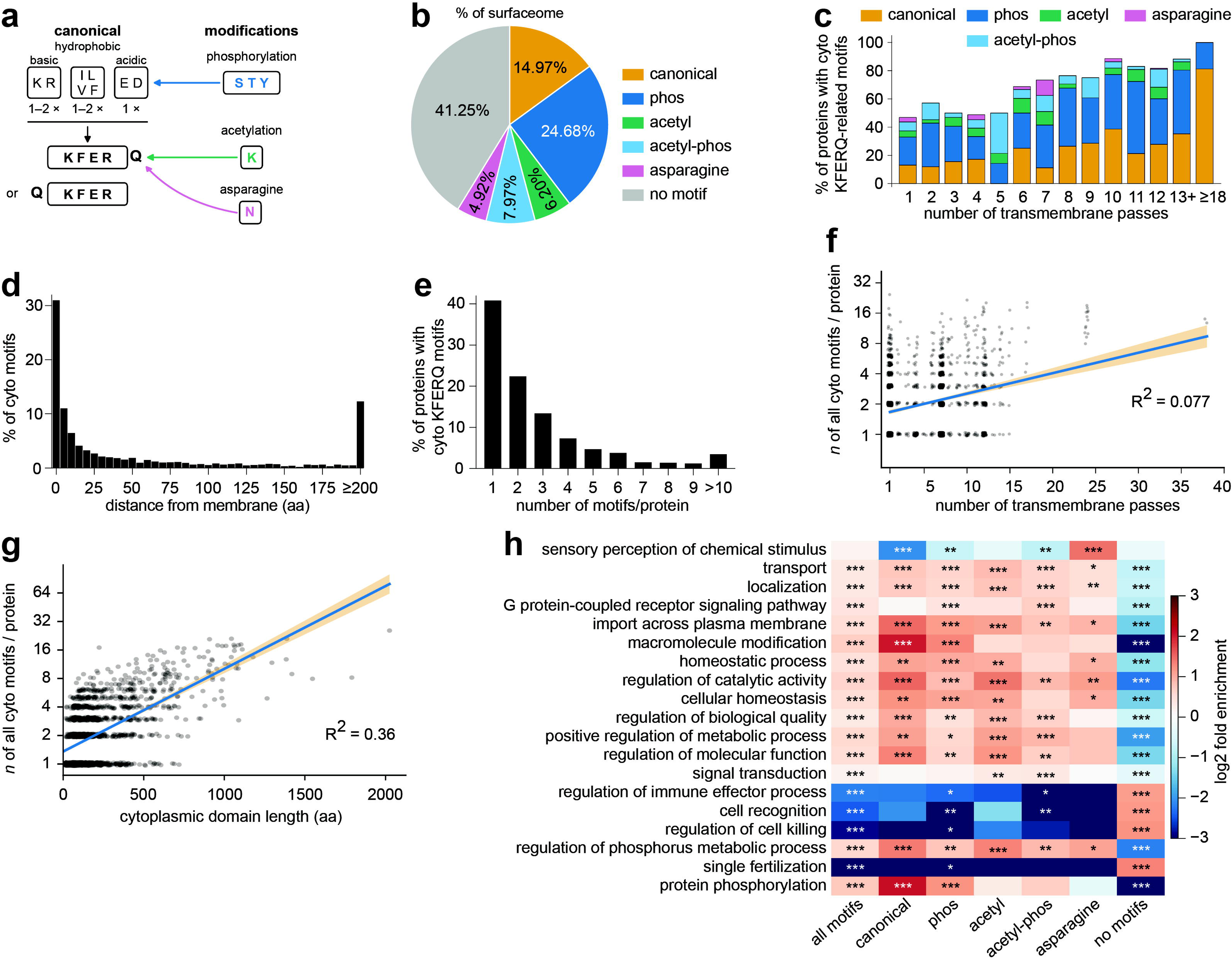
Cell surface proteins (CSPs) harboring KFERQ-like motifs in their cytoplasmic domains. (a) The rules of canonical, phosphorylation-inducible, acetylation-inducible, and asparagine KFERQ-like motifs. (b) Percentage of CSPs harboring the indicated classes of KFERQ-like motifs in their cytoplasmic domains. Occurrence of motifs is ranked as canonical > phosphorylation-inducible > acetylation-inducible, acetylation-phosphorylation-inducible. A protein with several motif types is assigned to its highest-ranking motif; asparagine-only proteins are a separate group (asparagine + phosphorylation motifs count as phosphorylation). (c) Percentages of CSPs harboring combinations of KFERQ-like motifs in their cytoplasmic domains by number of transmembrane (TM) passes. (d) The distance of the CSPs’ KFERQ-like motifs from the inner leaflet of the membrane (amino-acid residues). (e) The number of cytoplasmic KFERQ-like motifs/protein in CSPs. (f & g) Linear model for the correlation between the number of cytoplasmic KFERQ-like motifs and the number of transmembrane passes (f) or the cytoplasmic domain length (g). The blue line represents the ordinary least squares regression with 95% confidence intervals (yellow area). R2 is the goodness-of-fit. (h) Gene Ontology (GO) biological-process enrichment of cytoplasmic KFERQ-like motif in CSPs compared to the surfaceome (suppl. table 1). PANTHER GO-slim BP (log2), non-redundant terms (REVIGO 0.5): *FDR<0.05, **<0.01, ***<0.001.

Based on our findings from the bioinformatics analysis, we hypothesized that CSPs harboring KFERQ-like motifs in their cytoplasmic domains are potential substrates for a CMA-like pathway. We used cell surface biotinylation followed by streptavidin pull-down in HeLa cells. Affinity pull-down of biotinylated CSPs show rapid association with V5-Hsc70^6^ following CA77^7^ treatment **(Fig. 2a, b)**, suggesting Hsc70 recruitment to CSPs upon CMA activation. Using cell surface labeling chase analysis, we show that activation of CMA using CA77 is sufficient to induce the colocalization of CSPs with the lysosomes, an effect abolished by the CMA inhibitor polyphyllin-D (PPD)^8^ **(Fig. 2c, d)**.

**Figure 2.**
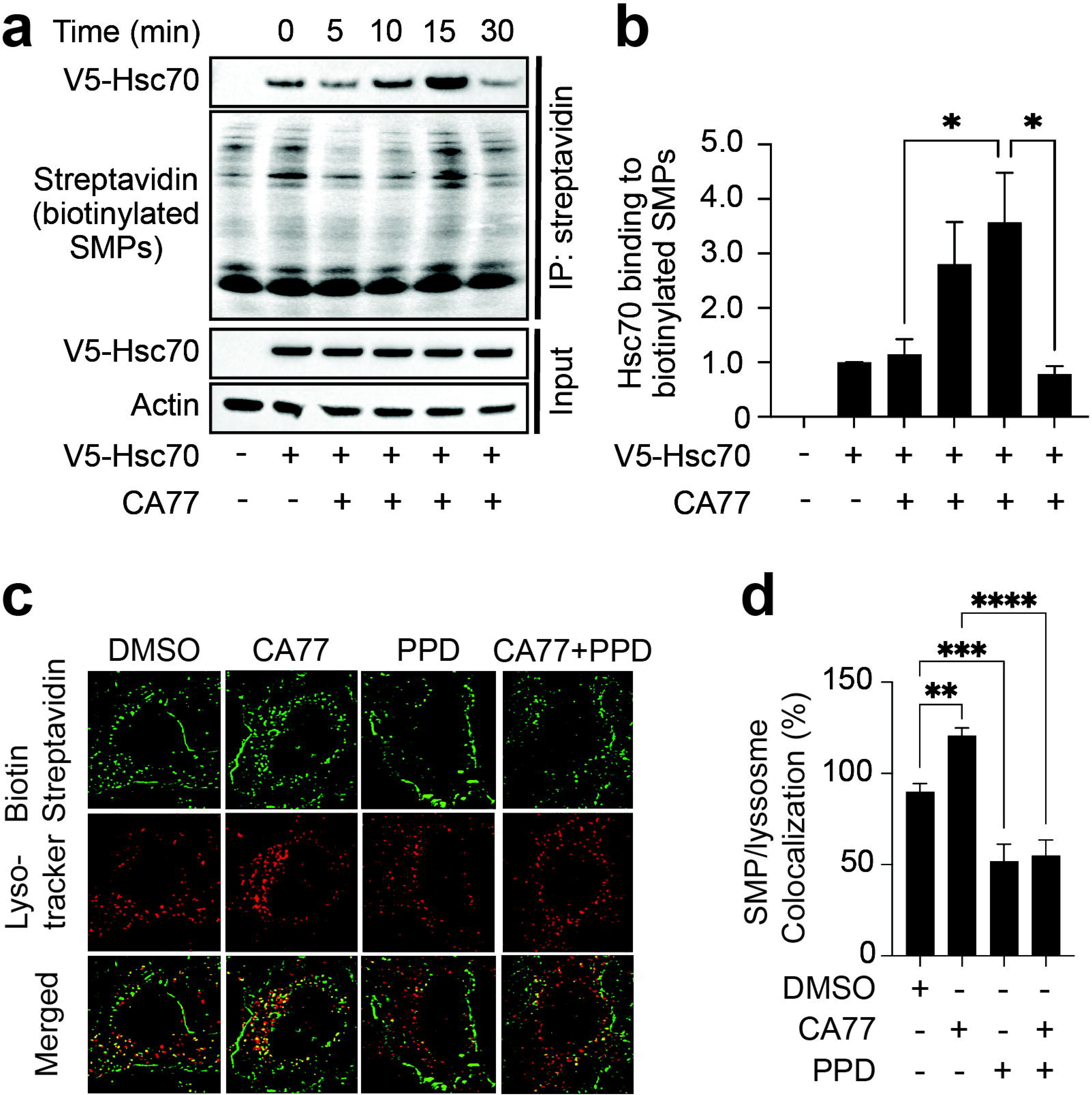
Chaperone-mediated autophagy (CMA) activation induces binding of Hsc70 to CSPs and translocates CSPs to the lysosomes. (a, b) Western blot (a) and quantification (b) of pulled down biotinylated CSPs’ association with Hsc70, which increases rapidly after CMA activation with CA77 in HeLa cells. *n* = 3, mean+/-SEM. * P = 0.033. One Way ANOVA, Tukey’s post-hoc test. (c) Biotinylated CSPs labeled with streptavidin-488 colocalize with lysotracker-red labeled lysosomes following CMA activation for 2-hr by CA77 an effect blocked by Polyphyllin D (PPD). (d) Quantification of colocalization of CSPs with lysosomes expressed as *Fisher-transformed Pearson coefficient*. *n* = 14, mean+/-SEM. *\*\*P*=0.0028, *\*\*\*\*P*<0.0001. One-Way ANOVA, Tukey’s post-hoc test.

Heat stress is a conserved cytoprotective stress response that induces heat shock proteins to protect cells from proteotoxic stressors including high temperature and induces CMA in specific contexts^9,10^. We tested whether HS induces CSPs translocation to the lysosomes and whether the KFERQ-like motifs are required for this translocation. We used cell-surface labeling chase analysis in HeLa cells plus or minus overexpression of a peptide with 6X-KFERQ-like motifs to neutralize Hsc70 vs. a control peptide with point mutated 6X-KFERQ-like motifs **(Fig. 3a, b)**. Our findings show that HS induces the colocalization of CSPs with the lysosomes in control cells and cells overexpressing the mutant KFERQ-like motifs but not in the cells overexpressing a peptide with the 6X-KFERQ-like motifs **(Fig. 3c, d)**, which suggests that HS-induced colocalization of CSPs with the lysosomes is KFERQ-motif dependent.

**Figure 3.**
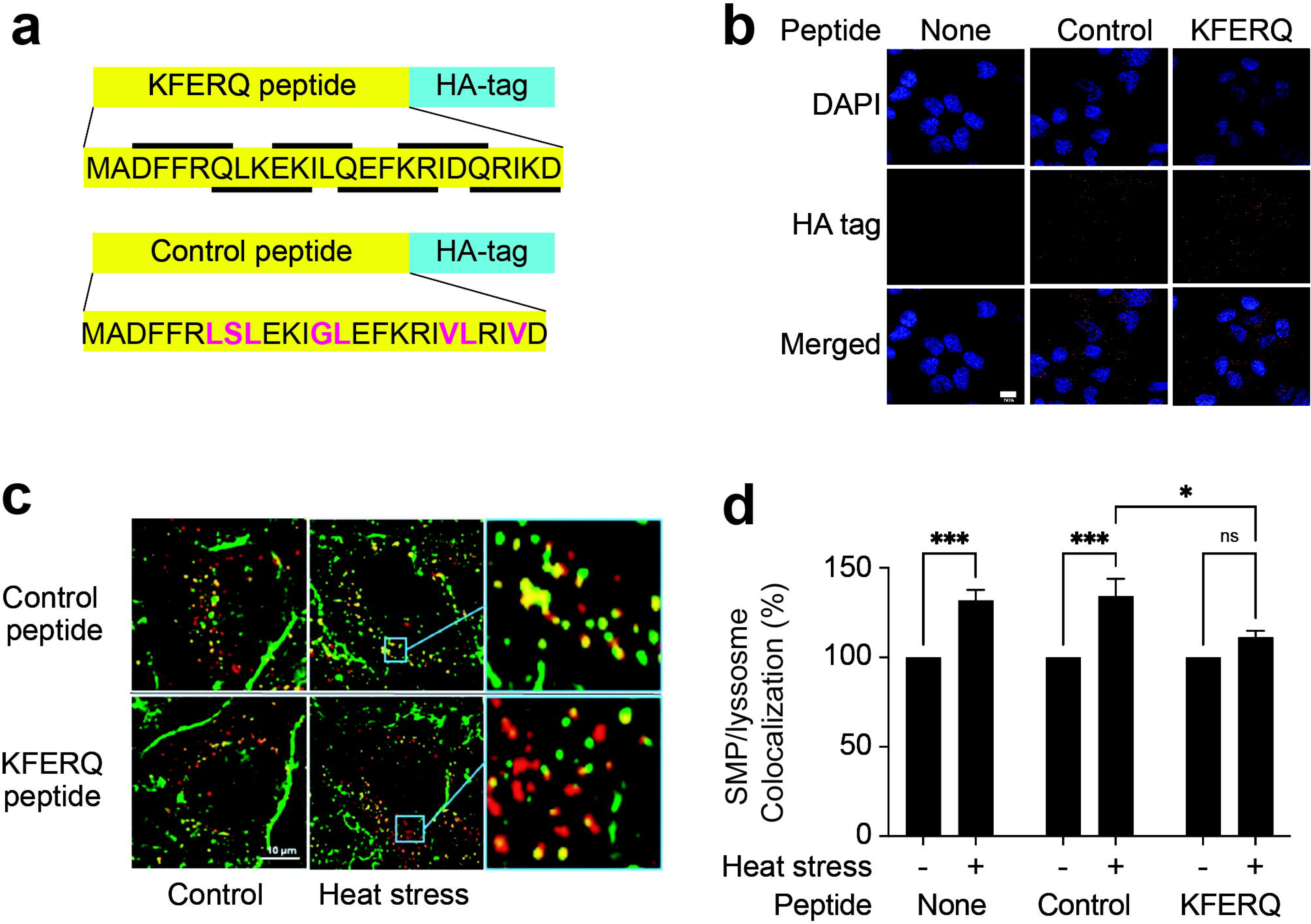
Heat stress induces colocalization of CSPs with the lysosomes in a KFERQ-dependent manner. (a) A diagram of the control and KFERQ peptide. (b) Confirmation of the HA-tagged control and KFERQ peptide expression in HeLa cells. (c) Heat-stress (40°C for 12.5min, then 37°C for to 2hr) induces colocalization of CSPs with the lysosomes in a KFERQ-dependent manner. (d) Quantification of colocalization of CSPs with lysosomes expressed as *Fisher-transformed Pearson coefficient. n* = at least 8, mean+/-SEM. *\*P*=0.0189, *\*\*\*P*=0.0009, 0.0001. Two-Way ANOVA (interaction *\*P*=0.0438, heat stress *\*\*\*\*P*< 0.0001, KFERQ peptide *\*P*=0.0438) Tukey’s post-hoc test.

To test the roles of CMA vs. macroautophagy in CSPs translocation to the lysosomes following HS, we used the haploid (HAP1) cells wild type (WT) vs. LAMP1, LAMP2, or ATG5 KO cells after confirming the respective lack of expression of the protein encoded by the knocked-out gene **(Fig. 4a)**. Additionally, we confirmed that the macroautophagy flux is functional in WT, LAMP1, LAMP2, but not ATG5 KO cells by monitoring LC3B lipidation following serum starvation **(Fig. 4b)**. HS induces the translocation of CSPs to the lysosomes in WT, LAMP1, and ATG5 KO but not in LAMP2 KO cells **(Fig. 4c, d)**. These data show that HS-induced translocation of CSPs to the lysosomes is LAMP2 but not LAMP1 or ATG5-dependent.

**Figure 4.**
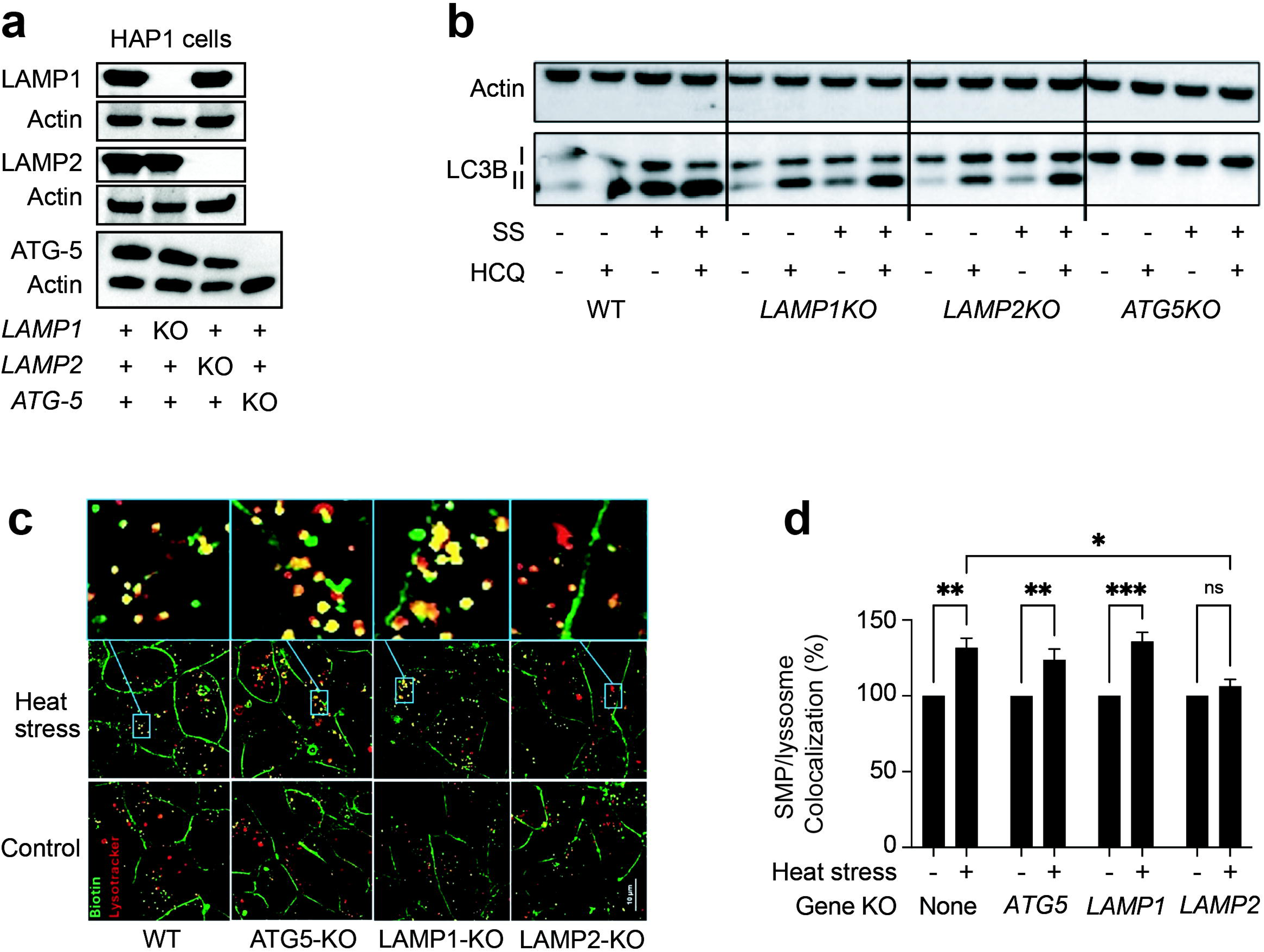
LAMP2 but not ATG5 is required for heat-stress induced translocation of CSPs to the lysosomes. (a) Western blot confirmation of *LAMP1, LAMP2* and *ATG5* KO in HAP1 cells. (b) Macroautophagy flux is intact in WT, LAMP1KO, and LAMP2KO but not ATG5KO HAP1 cells. Macroautophagy flux is tested by serum starvation (ss) +/- hydroxychloroquine (HCQ). (c) Heat-stress (40°C for 12.5min, then 37°C for to 2hr) induces colocalization of CSPs with the lysosomes in WT, ATG5KO, LAMP1KO, but not LAMP2KO HAP1 cells (d) Quantification of biotinylated SMPs colocalization with lysosomes expressed as *Fisher-transformed Pearson coefficient*. *n* = at least 5, mean+/- SEM. *\*\*P*=0.004, *\*\*P*=0.002, *\*\*\*P*=0.0009, *\*P*=0.02. Two-WAY ANOVA (interaction *\*P*=0.0360, heat stress *\*\*\*\*P*<0.0001, genotype *\*P*=0.0360) Tukey’s post-hoc test.

Taken together, our findings identify a previously uncharacterized CMA-like pathway that selectively delivers CSPs to lysosomes. Bioinformatic analysis revealed that most CSPs harbor cytoplasmic KFERQ-like motifs, most of which are inducible by phosphorylation or acetylation, suggesting a potential mechanism for regulated, signal-dependent cargo selection. Experimentally, CMA activation promoted rapid Hsc70 binding to CSPs and their lysosomal colocalization, an effect blocked by the CMA inhibitor PPD. Heat stress induced CSP lysosomal targeting that required KFERQ motifs and LAMP2 but not LAMP1 or ATG5, distinguishing this pathway from canonical macroautophagy and implicating LAMP2A as the likely lysosomal receptor. Future work should identify how CSPs are delivered to lysosomes via LAMP2, whether there is a crosstalk with endocytosis, which CSPs and post-translational modifications engage this pathway, and whether it controls their turnover under physiological conditions.

## Materials and methods

### Cell culture & transfection

HeLa (ATCC, Manassas, VA) and HAP1 (Revvity limited, Wales, UK) cells are cultured in low-glucose Dulbecco’s Modified Eagle Medium (DMEM) (Gibco Cat No. 11885084) containing 10% fetal bovine serum (FBS) (GeminiBio Cat No. 100-106-500). HeLa cells are transfected using the Polyfect transfection reagent (Qiagen. Cat No. 301105) at about 80% confluency. For 1ml of media, 1ug of plasmid DNA is diluted in 80ul serum-free DMEM, with 3ul Polyfect transfecting reagent that is added dropwise to the mix then vortexed on low speed. Transfection mix is incubated at room temperature for 10-15 min, then added to cells in a dropwise fashion. The medium is changed 24hrs later. Some cells are used 48 to 72 hours after transfection; others are used to establish a stable cell line with Hygromycin selection 24 hours after transfection.

### Plasmids

Hsc70-V5: pcDNA5/FRT/TO V5-HSPA8 is a gift from Harm Kampinga (Addgene plasmid # 19514). The sequences encoding the HA-tagged control and KFERQ peptides were cloned into pMEH365 which was derived from pMEH365-Hspa8-HA (a gift from Joshua Leonard, Addgene plasmid # 168219). The oligo encoding control: GGTACCACCATGGCCGACTTCTTCAGGCTGAGCCTGGAGAAGATCGGCCTGGAGTTCAAGAGGATCGTGCTGAGGATCGTGGACGCTAGC. The oligo encoding KFERQ: ATGGGCGACTTCTTCAGGCAGCTGAAGGAGAAGATCCTGCAGGAGTTCAAGAGGATCGACCAGAGGATCAAGGAC.

### Cell surface biotinylation

Cells plated on glass-bottom plates and cultured to an 85-95% confluency are brought to room temperature for 10 min, placed on ice, washed with ice-cold phosphate-buffered saline (PBS) 1x pH 7.4, then incubated in EZ-Link Sulfo-NHS-LC-LC-Biotin 0.667mg/ml (ThermoFisher Scientific. Cat No. 21338) diluted in cold PBS pH 8.0 for 15min, washed with cold PBS twice, incubated in Streptavidin Alexa Fluor-488 0.8mg/ml (ThermoFisher Scientific. Cat No. S11223) in cold PBS pH 7.4 for 15min, washed twice, and incubated in cold medium and slowly brought to room temperature over 10min.

### Heat stress

Freshly surface biotinylated cells are brought to room temperature and incubated at 40°C for 12.5min in low glucose DMEM containing 10% FBS pre-heated at 40°C with Leupeptin 100μM (Cell Signaling Technology. Cat No. 73618S), and Lysotracker Red DND-99 100nM (ThermoFisher Scientific. Cat No. L7528) then incubated at 37°C to complete 2hrs. Control cells are incubated at 37°C for 2hrs in low glucose DMEM containing 10% FBS pre-warmed to room temperature with Leupeptin 100μM, and Lysotracker Red DND-99 100nM. Cells are fixed with 4% Paraformaldehyde (PFA) and images are taken using the ECHO Revolve microscope (R4, Echo, San Diego, CA, USA).

### Pharmacological treatment

Freshly surface biotinylated cells are brought to room temperature and treated with room temperature low glucose DMEM+10% FBS containing 10μM CA77 (MedChemExpress Cat No. HY-134923), 3μM Polyphyllin D (PPD) (APExBio Cat No. N1925), or DMSO control. All treatments contained Leupeptin 100μM, and Lysotracker Red DND-99 100nM and were incubated at 37°C for 2hrs. Cells are fixed with 4%PFA and imaged.

### Colocalization Quantification

To assess colocalization between lysosomes and CSPs we use FIJI with the Pearson-Spearmen correlation (PSC) plug-in. We obtain the Pearson coefficient value (r) which we fisher transform and then subtract baseline values and calculate the colocalization change between conditions. Leupeptin only treatment serves as control for normalization.

### Affinity pull-down

HeLa cells transfected with V5-Hsc70 for 24hr were surface biotinylated, then washed in ice-cold PBS and brought to room temperature. The cells are then incubated at room temperature with 30μM CA77 in low glucose DMEM+10% FBS. Cells are harvested on ice in lysis buffer containing 10 mM sodium phosphate pH 7.2, 1% NP-40, 100mM Sodium chloride, 2mM EDTA, 50mM sodium fluoride, 200μM sodium orthovanadate, 0.5μg/mL antipain, 1 μg/mL leupeptin, 1 μg/mL aprotinin, 1 μg/mL chymostatin, and 1 μg/mL pepstatin A, protease inhibitor. Cell lysates are passed through a 27-gauge syringe 10 times, incubated on ice for 15 min, then cleared by centrifugation at 3,000×g for 10 min at 4 °C. Equal amounts of total protein are incubated with Pierce™ High-Capacity NeutrAvidin™ Agarose (ThermoFisher Scientific Ct No. 29202) for 2hrs at 4°C with rotation. The beads are washed 5 times by a series of centrifugation (at 735 × g) and resuspension using IP lysis buffer. Elution with reducing sodium dodecyl sulfate (SDS) loading buffer containing β-Mercaptoethanol (BME), boiled and separated by centrifugation (at 1000×g). The supernatant is then collected, and proteins are size separated using standard Western blot analysis.

### Western Blot Analysis

Proteins from affinity pull down samples are size separated using standard Western blot analysis. Gel electrophoresis is conducted on NuPAGE™ Bis-Tris Mini Protein Gels, 4–12% (Invitrogen Cat No.NP0321BOX). Proteins are transferred to PVDF membranes by semi-dry transfer. Membranes are blocked using 5% non-fat dry milk in Tris buffered saline (TBS) overnight on a shaker at 4°C. Primary antibodies diluted in tris buffered saline plus 0.1% Tween-20 (TBST) are incubated overnight at 4°C on a shaker. Immunoblotting is performed using the following primary antibodies; mouse anti-V5 1:1000 (BioLegend Cat No. 680602), Streptavidin-HRP 1:1000 (ThermoFisher Scientific Cat No. 434323), beta Actin HRP 1:1000 (GeneScript Cat No. A00730-100). The next day membranes are washed in TBST for 5-min 3 times, then secondary antibodies in 5% milk in TBST were added to the membranes for 1hr at room temperature on a shaker. The protein bands are observed using a Bio-Rad ChemiDocTM MP Imaging System after incubating the membranes in enhanced chemiluminescent (ECL) horseradish peroxidase (HRP) substrate (ThermoFisher Cat No. 34580). NIH ImageJ quantification of Western blots band intensities is normalized to actin protein levels.

### Statistical Analysis

Unless otherwise indicated, statistical analysis is performed using Prism software (GraphPad). Statistical tests ware used with alpha level at 0.05. Two group comparisons are evaluated using two-tailed *t-*test. Multiple group comparisons were evaluated using one-way analysis of variance (ANOVA) followed by Tukey’s multiple comparison post hoc test. Data were expressed as mean ± SEM.

### Bioinformatic analysis

*Motif definition and topology*: UniProtKB/Swiss-Prot reviewed human entries for the human in-silico surfaceome^1^ were used for the analysis. Identification of cytoplasmic topology was performed using UniProt annotation. For proteins with no UniProt TRANSMEM feature or no inside/outside annotation topology was determined using TOPDB v3.3, HTP, PDBTM20250404, OPM, TmAlphaFold v1.1.1, and Protter respectively. The KFERQ-like motifs in the cytoplasmic domains of CSPs were identified using the KFERQ-finder web-based resource^3^.

*Correlation of motifs/protein with TM passes and cytoplasmic domain length*: Motif counts were related to cytoplasmic domain length and number of TM passes by ordinary least-squares regression of log2 motif counts in proteins with at least one motif and by Spearman correlation and compared with a null model of residue-shuffled cytoplasmic domains (200 shuffles per domain).

*Gene Ontology biological-process enrichment* of each motif class against the whole surfaceome background was performed using PANTHER overrepresentation API (PANTHER 19), annotation set PANTHER GO-slim BP, Fisher’s exact test with FDR, reference list = all surfaceome proteins. (PANTHER version 19.0 Released 2024-06-20). Both enriched (+) and depleted (-) terms are reported. REVIGO (revigo.irb.hr) used for GO term redundancy removal.

## Acknowledgment

This work was supported by an MSCRF Discovery Grant-2023 (MSCRF-30053631) to MMH.

## References

(1) Bausch-Fluck, D., Goldmann, U., Müller, S., van Oostrum, M., Müller, M., Schubert, O. T., and Wollscheid, B. (2018) The in silico human surfaceome. Proc Natl Acad Sci U S A 115, E10988–E10997.

(2) Cullen, P. J., and Steinberg, F. (2018) To degrade or not to degrade: mechanisms and significance of endocytic recycling. Nat Rev Mol Cell Biol 19, 679–696.

(3) Kirchner, P., Bourdenx, M., Madrigal-Matute, J., Tiano, S., Diaz, A., Bartholdy, B. A., Will, B., and Cuervo, A. M. (2019) Proteome-wide analysis of chaperone-mediated autophagy targeting motifs. PLoS Biol 17, e3000301.

(4) Dice, J. F., Terlecky, S. R., Chiang, H. L., Olson, T. S., Isenman, L. D., Short-Russell, S. R., Freundlieb, S., and Terlecky, L. J. (1990) A selective pathway for degradation of cytosolic proteins by lysosomes. Semin Cell Biol 1, 449–455.

(5) Dice, J. F. (2007) Chaperone-mediated autophagy. Autophagy 3, 295–299.

(6) Hageman, J., and Kampinga, H. H. (2009) Computational analysis of the human HSPH/HSPA/DNAJ family and cloning of a human HSPH/HSPA/DNAJ expression library. Cell Stress Chaperones 14, 1–21.

(7) Bourdenx, M., Martín-Segura, A., Scrivo, A., Rodriguez-Navarro, J. A., Kaushik, S., Tasset, I., Diaz, A., Storm, N. J., Xin, Q., Juste, Y. R., Stevenson, E., Luengo, E., Clement, C. C., Choi, S. J., Krogan, N. J., Mosharov, E. V., Santambrogio, L., Grueninger, F., Collin, L., Swaney, D. L., Sulzer, D., Gavathiotis, E., and Cuervo, A. M. (2021) Chaperone-mediated autophagy prevents collapse of the neuronal metastable proteome. Cell 184, 2696–2714.e25.

(8) Rf, D., Cj, Q., Y, Y., Ll, H., Cm, X., Kd, W., Ry, W., Yz, X., and Ly, K. (2025) Discovery of a potent inhibitor of chaperone-mediated autophagy that targets the HSC70-LAMP2A interaction in non-small cell lung cancer cells. British journal of pharmacology 182.

(9) Zhuang, Y., Zhang, X., Zhang, S., Sun, Y., Wang, H., Chen, Y., Zhang, H., Zou, P., Feng, Y., Lu, X., Chen, P., Xu, Y., Li, J. Z., Gao, H., Jin, L., and Kong, X. (2025) Chaperone-mediated autophagy manipulates PGC1α stability and governs energy metabolism under thermal stress. Nat Commun 16, 4455.

(10) Wang, T., Liu, X., Feng, X., Zhang, Z., Lv, R., Feng, W., Zhou, Y., Liao, X., Tang, H., and Xu, M. (2025) GPX4 degradation contributes to heat stress-induced liver injury via chaperone-mediated autophagy. Biochimica et Biophysica Acta (BBA) - Molecular Cell Research 1872, 119988.

